# Beyond per-plate QC: tracking assay stability and cell line health across longitudinal screening campaigns with CORAL

**DOI:** 10.64898/2026.12.17.774969

**Authors:** Mukta Ubale, Fakhar U. Singhera, Abby Coleman, Mickey Huang, Sevde Coban, Roi Bagsic, Jerry S.H. Lee, Xingyao Chen

**Affiliations:** Ellison Medical Institute, 12414 Exposition Blvd, Los Angeles, CA 90064, USA; Mork Family Department of Chemical Engineering and Materials Science, 925 Bloom Walk HED 216, University of Southern California, Los Angeles, CA 90089, USA; Department of Medicine/Oncology, Keck School of Medicine, University of Southern California, Los Angeles, CA 90033, USA; Department of Quantitative and Computational Biology, University of Southern California, Los Angeles, CA 90089, USA

**Keywords:** High-throughput screening, quality control, quality assurance, longitudinal quality control, statistical process control, dose-response analysis

## Abstract

Cell-based high-throughput screening is used for systematic evaluation of cellular responses to perturbations and conventionally relies on per-experiment quality control (QC) metrics to assess assay performance. This approach may overlook biological (cell line heterogeneity and drift) and technical (changes in instruments or experimental procedures) variability that can alter assay performance across longitudinal campaigns. These changes may remain undetected when examining experimental data in isolation and highlight the necessity for quality assurance (QA) through proactive, longitudinal system-level monitoring and process control. We developed Cell Line Outlier Reporting and Analysis (CORAL), an R Shiny application that combines conventional QC metrics with longitudinal QA. CORAL integrates experimental measurements with laboratory information management system (LIMS)-derived metadata to continuously track assay performance by both cell line and experimental contexts. It generates longitudinal views and flags deviations from user-defined acceptance criteria, supporting the development of QA protocols, control charting and triggers for corrective action.

CORAL performance was evaluated using three simulated viability-screening campaigns (PC3 and LNCaP cells) informed by experimental data. In campaign 1, CORAL flagged a plate within an experiment that met Z’-factor acceptance criterion (Z’ > 0.5) but fell below the historical average with Z’ = 0.56 due to the failed plate with Z’ = 0.24 and an average coefficient of variation (CV) of 21.7%. In campaign 2, increased variability in treatment wells was identified despite all experimental Z’ factors remaining above the criterion based upon longitudinal deviations and coincided with an experimental modification. In campaign 3, vehicle control signals in LNCaP cells progressively declined accompanied by a decrease in Z’-factor from 0.90 to 0.33 across 16 experiments, while PC3 assay performance remained stable.

These simulations demonstrate CORAL’s ability to identify both isolated (QC) and systematic failures (QA). By integrating longitudinal QC metrics with pharmacological responses and experimental metadata, CORAL provides a framework for investigating potential sources of variability, especially in small- to mid-sized screening organizations.

## Introduction

Cell-based high-throughput screening (HTS) methods are widely used in modern drug discovery to evaluate compound activity across large panels of disease-relevant cell models. The scalability and experimental tractability of immortalized cancer cell lines have made them indispensable tools for modeling therapeutic response, identifying mechanisms of drug sensitivity and resistance, and prioritizing compounds for downstream preclinical development.^1–3^ Landmark efforts, such as NCI-60, the Cancer Cell Line Encyclopedia (CCLE), and the Genomics of Drug Sensitivity in Cancer (GDSC) project, have established the value of standardized, large-scale drug profiling across cancer cell lines.^1,3–6^

Despite these efforts, reproducibility and quality assurance (QA) of cell-based assays remains a persistent challenge. Cultured cell lines are subject to misidentification, cross-contamination, microbial contamination and biological drift leading to altered experimental outcomes.^7–9^ Large pharmacogenomic studies have shown that genomic and transcriptomic drift can introduce uncontrolled variability into screening workflows, further compounded by differences in passage number, media adaptation, and experimental procedures.^8–11^ Although established screening initiatives, such as NCI-60 and GDSC, have well-defined standards and procedures for large-scale *in vitro* pharmacology studies, reproducing screening environments across institutes remains challenging due to differences in experimental infrastructure, assay optimization and lack of longitudinal QA criteria within and across cell-based assays.^12,13^

Ben-David et al. analyzed 27 independently propagated strains of the breast cancer cell line MCF-7 across multiple laboratories and found extensive genomic, transcriptional, and phenotypic divergence. When the MCF-7 strains were screened against 321 anticancer compounds, at least 75% of compounds that strongly inhibited some strains had no detectable activity in others.^11^ Similarly, Reddin et al. found substantial variability within the NCI-60 screen despite highly standardized experimental conditions. Among compound-cell line combinations tested in more than 100 independent biological replicates, 70.5% showed a greater than 1000-fold difference in concentrations required to inhibit cell growth by 50% (GI_50_).^14^ Longitudinal variability remained high after outlier removal and in analyses restricted to a common concentration range or to quality controlled data due to intrinsic biological and laboratory factors.

Together, these studies highlight the impact of biological drift and experimental variability on drug response measurements across and within laboratories. Conventional quality control (QC) metrics such as Z’-factor assess control separation within a plate. A plate can meet the Z’-factor acceptance criterion even as variability increases among the treatment wells or over successive longitudinal replicates. Consequently, gradual changes in assay performance may go undetected even when individual plates meet established QC criteria.

This highlights the need for institute-level quality assurance (QA) frameworks that routinely monitor assay performance and cell line stability across longitudinal screening campaigns. The quality of screening data also matters for algorithm training such as with artificial intelligence (AI) models to predict drug response. Predictive models of drug response are only as reliable as the experimental data on which they are trained. Models can learn technical artifacts such as batch effects as if they were predictive features,^15^ and undetected biological drift in screening data may similarly influence downstream predictions.^10,11^ This need is acute in smaller research laboratories where a few cell lines are passaged continuously with instrument and reagent lots changing irregularly and limited analytical bandwidth making it difficult to identify longitudinal drift.

### Related work

Quality control, pharmacological modeling, and longitudinal biological monitoring are often treated as separate analytical tasks. Downstream and per-experiment QC monitor tools exist and provide robust infrastructure for normalization, curve fitting and hit identification. These computational tools include open-source CellHTS2,^16^ and dose-response modeling frameworks such as R’s drc package.^17^ Commercial platforms include Genedata Screener and TIBCO Spotfire.^18,19^

Longitudinal QA has been developed in adjacent assay and omics fields. In targeted proteomics, MSstatsQC employs statistical process control methods such as time-weighted control charts and change point analysis.^20^ BeadWatch monitors Luminex bead-based immunoassays using Levey-Jennings charts to identify trends in instrument, reagent, and operator performance.^21^ PALMO supports longitudinal multi-omics analysis through variance decomposition and time-course analysis,^22^ while TotalLab’s TrendLab plots assay standards, controls, and results over time and flags deviations from user-defined acceptance ranges.^23^ These tools demonstrate the value of monitoring QC metrics longitudinally across experiments to develop fit-for-purpose QA criteria. In cell-based screening, longitudinal assessment of assay performance and cell line stability requires integrating a change in assay performance requires relating plate-level QC metrics to reference compound pharmacology, culture passage history, and experimental metadata.

### Framework and design objectives

To address this need, we developed Cell Line Outlier Reporting and Analysis (CORAL), an R Shiny application that integrates conventional QC and longitudinal QA into screening workflows. CORAL follows a three-stage diagnostic workflow that mirrors how a scientist investigates an unexpected experimental result. The workflow first assesses assay quality, then compares reference compound responses across experiments, and finally identifies longitudinal QA/QC deviations and displays recorded events that may help explain their potential causes.

The platform was designed to (1) monitor assay performance by cell line and passage across screening campaigns, (2) assess the consistency of reference compound responses across experiments and (3) provide an accessible, easily deployable QC/QA framework that integrates into existing in vitro screening pipelines without requiring extensive computational expertise. These objectives reflect the needs of small- and mid-sized laboratories with limited analytical resources, and CORAL enables this through continuous assessment of assay performance and biological stability by organizing all experimental data according to cell line identity and longitudinal history.

### Design and Implementation

CORAL was implemented in R Shiny to support browser-based visualization, interactive data exploration, and integration with institutional screening infrastructure. The application can query an institutional database or read a local file.

The platform comprises three interconnected components (Figure 1). The first retrieves experimental data and associated metadata from the laboratory information management system (LIMS) or a local file. The second processes these data to assess assay quality, characterize compound dose-response relationships, and identify changes in assay performance over time. Finally, the third presents the analytical results through an interactive, browser-based dashboard.

**Figure 1:**
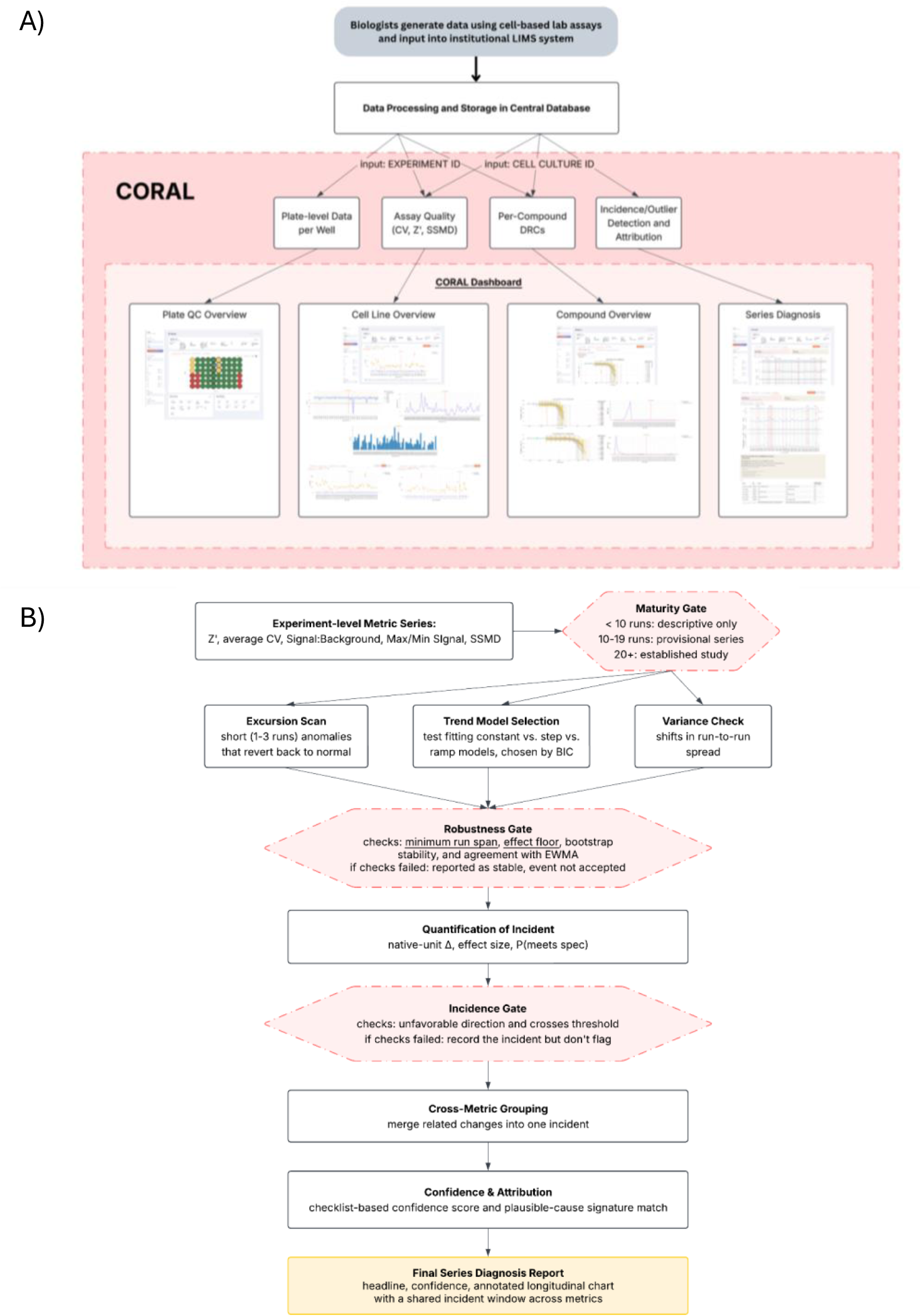
(a) CORAL architecture and dashboard. The institutional workflow links assay measurements and LIMS metadata to four views. **(b) Series Diagnosis pipeline.** This informs the Series Diagnosis view and is a series of decision gates. The experimental-level metrics must pass a maturity gate that limits report types based on number of historical runs. Three detectors run in parallel (excursion, trend model selection, and variance check). Candidate changes clear a robustness gate or are reported as stable. Accepted changes are quantified (in native units) and must pass the incident gate to check for unfavorable directions. Related changes are merged across metrics into one incident, assigned a confidence score and a plausible-cause match and rendered as the final report. The Dashed hexagons denote the gates.

### Integration with Institutional Data Infrastructure

CORAL was designed to integrate directly into an in *vitro* screening data pipeline centered around a LIMS. In the institutional deployment, the user supplies an experimental identifier to automatically retrieve experimental information including assay measurements, metadata, plate layouts, treatment annotations, and control assignments. Additionally, CORAL requires the user to enter a cell-culture identifier to query the database for longitudinal data associated with the cell culture. Users can restrict the cell line history by study and experiment type to more directly compare experiments performed under similar conditions.

Required data include the experiment ID, cell culture ID, raw readouts mapped to plate layouts, and metadata defining replicate groups and controls. Different plate layouts and plate sizes are supported given well position labels. Raw data are transformed into an internal representation for downstream QC, longitudinal QA comparison, and dose-response analysis. CORAL organizes these data by cell line identity and passage history so that every computed metric can be tracked through time and cross-referenced against experimental metadata. Supplementary Methods S1 lists the required and optional database fields used by CORAL.

## Data Processing and Analysis Layer

### Cell Line Overview: confirming assay quality

The cell line overview page reports a panel of plate-level metrics to assess whether the assay is performing as expected. Because each metric is sensitive to a different failure mode, they are interpreted jointly rather than through a single acceptance criterion. The *Z*′-factor summarizes assay robustness as the separation between positive and negative controls relative to their combined variability.^24^

The Z’ factor depends on the standard deviations of the controls, which can be imprecise when estimated from a few replicate wells. The coefficient of variation (*CV*) quantifies replicate precision relative to the group mean. An elevated CV may indicate experiments with pipetting variability, inconsistent cell plating densities, or major deviations in cell growth. Like Z’, CV is sensitive to uncertainty in the estimated standard deviation.

CORAL also computes strictly standardized mean difference (*SSMD*) as a robust effect-size measure of control separation.^25^ Because near-zero control variance inflates SSMD in low-replicate layouts, CORAL flags SSMD as unstable under that condition. SSMD is reported alongside Z′ as a complementary measure of assay quality. Both Z′ and SSMD can remain stable when both control populations drift together, masking absolute signal loss. To identify such changes, CORAL displays raw control measurements across experiments. The definitions and equations for Z′, CV, and SSMD are provided in Supplementary Methods S2.

### Compound Overview: assessing cell line health through pharmacology

Once assay quality is established, the compound overview page uses dose-response behavior to assess cell line health via reference compound responses. Even when an assay meets QC criteria, changes in measured potency may reflect biological or technical variability. Normalized viability measurements were fit using four-parameter logistic (4PL) regression to characterize compound potency and response dynamics allowing direct comparisons across experiments. Because this module requires a concentration axis, it is applied only to the subset of a cell line’s experiments that follow a dose-response design, while the QC metrics above continue to draw on the full experimental history.

To quantify the longitudinal reproducibility of potency for a reference compound, CORAL computes a moving minimum significant ratio (*MSR*) from the fitted potency values of a user-selected reference compound across a cell line’s experiments.^26,27^ Systematic increases in the moving *MSR*, or trends in the underlying potency series, provide a sensitive indicator of compound degradation, passage-dependent shifts in drug sensitivity, or instrument-associated variability in dose-response measurement. Supplementary Methods S2 describes the 4PL model and MSR calculation.

### Series Diagnosis View: automating diagnosis of deviations

The series diagnosis view identifies where deviations begin and uses metadata to suggest possible causes. Four design choices guide this analysis (Figure 1b).

First, the pipeline says only as much about a metric as its evidence supports. Each metric is analyzed as its own run-ordered series, since Z’, CV, signal window, and SSMD fail in different ways. A maturity gate reports short series descriptively and engages the full incident pipeline only after a metric has accumulated 20 runs. Series with 10-19 runs are provisional.

Second, detection is split by type of change. An excursion scan identifies short runs of points that depart from baseline and then return such as brief, self-reverting events like a failed plate. Setting these runs aside, CORAL tests which pattern best fits the data. It compares constant, step and ramp models using information criterion, a score that balances fit against model complexity to test for sustained shifts and slow drift. A variance check tests for changes in run-to-run spread to see if the scatter has widened or narrowed. This helps keep a brief event from being mistaken for, or masking a slow drift.

Third, two gates determine which changes warrant a QC versus QA alert. The robustness gate requires a change to persist, exceed a practical effect-size threshold, remain stable under resampling, and be corroborated by an independent detector. Agreement between methods with different failure modes keeps false alarms low in the short series typical of small laboratories. The incident gate then flags a change only if it moves in an unfavorable direction (rising noise, falling Z’, a shrinking signal window) and crosses a user-adjustable threshold. Other changes are recorded without triggering an alert.

Fourth, concurrent changes across metrics are merged into one incident. CORAL quantifies each change in native units and reports the effect size and the fraction of runs meeting specifications before and after the change. Each incident is matched against recorded metadata and characteristic signatures to propose a possible cause with a confidence score and is labeled resolved or ongoing. CORAL leaves acceptance decisions to the scientist. Specific thresholds, parameters, and confidence scoring procedures are defined in detail in Supplementary Methods, S3.

### Visualization and Reporting Layer

CORAL generates interactive plate maps that reproduce the physical layout of experimental microplates and visually encode assay-specific measurements, including viability, luminescence intensity, growth inhibition, and death-rate metrics. Each well is color-coded according to normalized assay response values, enabling rapid visual identification of spatial artifacts and systematic assay abnormalities (Figure 2a) with each well having a hover pop-up providing access to well-level metadata. These interfaces were implemented using Plotly-based interactive dashboards. For each metric, preset “Red” and “Beige” thresholds are provided based on general QC principles (Supplementary Methods, S3) and can be user adjusted.

**Figure 2:**
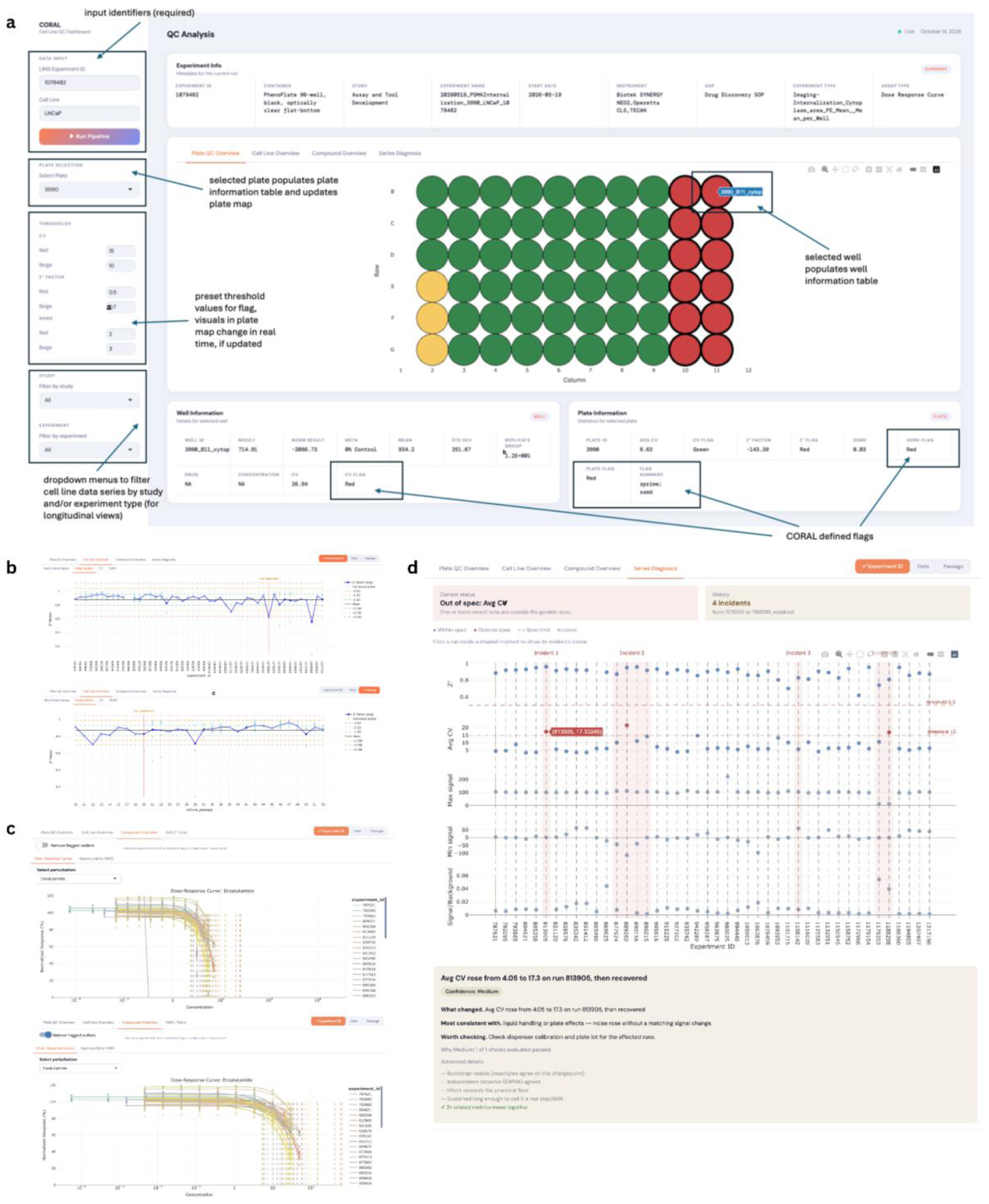
Plate QC Overview. (a) Annotated screenshot of the CORAL interface for a representative LNCaP experiment. Required identifiers (LIMS experiment ID and cell line) are entered in the left panel, and the selected plate populates the plate map and plate information table. Preset Red and Beige thresholds for CV, Z’, and SSMD are editable and the plate map updates in real time; study and experiment filters restrict the longitudinal views. Wells are colored by the flag status of their replicate group (green, acceptable; beige, marginal; red, failing). Selecting a well populates the well information table (raw and normalized result, mean, standard deviation, replicate group, concentration, CV, and CV flag), and the plate information table reports average CV, Z’, and SSMD with their flags and a flag summary. **Longitudinal views of the Cell Line Overview, Compound Overview, and Series Diagnosis pages:** (b) Experiment-averaged Z’ plotted by experiment ID (top) or culture passage (bottom), with individual plates shown as small points, the campaign mean, and +/-1, 2, and 3 SD bands; the selected experiment is marked in red. (c) Dose-response curves for a selected compound (enzalutamide) overlaid across experiments and colored by experiment ID, before (top) and after (bottom) enabling the “Remove flagged outliers” option, which excludes experiments with a Red plate flag or a non-converged fit. (d) Series Diagnosis report: a status and history summary, stacked one-dot-per-run metric panels sharing one experiment-ID axis with spec limits and a shaded band for each incident, and a narrative panel (headline, confidence, “what changed,” “most consistent with,” “worth checking”).

All plate-level flagging was performed against user-configurable thresholds applied as a three-tier (acceptable/marginal/failing) scheme, allowing acceptance criteria to be adapted to specific assays and cell lines rather than inherited from conditions optimized for large-consortium screening.

### Cell Line Overview: metrics plotted across experiment, time, and passage

The cell line overview page highlights longitudinal data across both the entire cell culture’s data series and the current experiment selected (Figure 2b). Separate sub tabs visualize raw control values using a scatterplot, per-plate and per-experiment *Z*′ and average *CV%* using line plots, and a bar plot for *SSMD* values. Users can filter for a specific study name and/or experiment type. Each view can be displayed longitudinally by experiment ID, experiment run date, or cell culture passage number. Ordering by experiment ID or run date helps show when a change in assay performance occurred, while grouping by passage number helps reveal trends that may be associated with time in culture.

### Compound Overview: dose-response curves across all perturbations

Dose-response visualizations display replicate measurements alongside fitted mean curves and variability bands, and several curve characteristics are diagnostically relevant. Experiments are grouped by compound and color-coded by the selected grouping variable (experiment ID, date or passage number), and run to support side-by-side comparison. Users can select any compound tested during the campaign from a dropdown menu.

Users can exclude experiments with a red flag (failed experiments) or with fits that do not converge by selecting “Remove flagged outliers” (Figure 2c). A line plot displays the moving MSR for every compound. MSR windows containing invalid fits (e.g. failed to converge) are also filtered out by the “Remove flagged outliers” option. All of the longitudinal graphs are interactive, allowing users to select and isolate individual experiments from the legend.

### Series Diagnosis View: comprehensive report of problematic incidents

Each assay’s diagnosis is rendered as a single consolidated report (Figure 2d) with three parts. First, a status/history summary giving a pass/fail read over the trailing six runs against spec and the most recent incident’s run span and resolved/ongoing state. Second, stacked, one-dot-per-run panels sharing a single experiment-ID axis across every metric, with the generic spec line and a lightly shaded fail zone drawn only once a metric reaches established maturity. Every incident is drawn as one shaded band spanning all metric panels simultaneously, so a change shared across metrics is visually obvious as a single event. Third, a narrative panel beneath the chart containing a headline, confidence summary, “what changed,” “most consistent with,” and “worth checking” with the underlying statistics (BIC values, bootstrap stability, the full region table) collapsed behind an “Advanced details” control rather than shown by default.

### Testing and Validating with Synthetically Generated Cell Line Viability Data

Although CORAL’s infrastructure was developed and tested using institutional drug campaign data, those data are proprietary to the originating studies and unavailable for publication. We therefore evaluated CORAL against synthetic data whose noise structure was informed by experimental PC3 and LNCaP CellTiter-Glo viability screens. The simulator was written in R, integrates directly with the CORAL data pipeline, and mimics the data structure of a basic CellTiter-Glo-like viability assay using well-characterized prostate cancer cell line models (PC3, LNCaP).^28,29^ Each simulated 96-well plate contains vehicle and positive controls plus three reference compounds tested across eight concentrations in technical triplicate, with true viability following a four-parameter logistic dose-response model whose parameters are redrawn for every experiment, so that plate-to-plate spread reflects measurement noise only (Supplementary Methods, S2, Table S1). The reference compounds were chosen for qualitatively distinct behavior: staurosporine (potent, near-complete kill), paclitaxel (potent, partial effect), and enzalutamide (AR-directed, weak in AR-null PC3 and partially effective in AR-dependent LNCaP, consistent with published screens^29–31^). Staurosporine and paclitaxel potencies were anchored to IC50 values reported in GDSC and DepMap,^6,28,32,33^ whereas enzalutamide, which is not characterized in either database, was parameterized from its published AR-status response pattern. Luminescence is generated from a hierarchical noise model combining experiment-, plate-, well-, and reader-level variability (Supplementary Methods, S4), and experiments follow an irregular schedule with monotonically increasing passage number, as in a real campaign. Perturbations are injected as discrete events with a type, severity, shape (step, ramp, transient, or recovery), and selectors that restrict which wells they affect. Six event types (Supplementary Methods, Table S2) form the basis of the three case-study campaigns in Table 1. The simulator also writes ground-truth tables of configured events and per-well event exposure, and the exported CORAL data include only metadata CORAL can see (instrument, SOP, culture passage, container, and assay and experiment type); operator, reagent lot, liquid handler, compound lot, and culture batch are logged internally but withheld, so attribution is tested only on observable metadata. Synthetic data provide a ground truth for detection, timing, and attribution, but they do not replace real campaigns as evidence of practical utility. The results below are therefore interpreted as tests of whether CORAL detects, times, and attributes known events in representative scenarios.

**Table 1.** Injected perturbations for each case-study campaign, with the experiments affected, the metadata exported to CORAL, and the expected CORAL response.

| **Dataset** | **Lines (experiments × plates)** | **Event** | **Shape** | **Experiments** | **Magnitude (at full severity)** | **Metadata visible to CORAL** |
|---|---|---|---|---|---|---|
| Case study 1: stable campaign | PC3, LNCaP (24 × 2) | Benign reader swap | Step | 13 → end | Gain +15% | Instrument → Reader B |
|  |  | Single-plate failure (PC3, plate 2) | Transient | 19 only | Signal ×0.6; added reader noise SD 50,000 | None (operator logged internally, not exported) |
| Case study 2: chronic precision drift | PC3 (24 × 1) | Dispensing drift (treatment wells only) | Ramp | 8 → 14 | Well-noise CV +0.25; delivered-concentration CV +0.50 | None |
|  |  | Dispensing recovery | Recovery | 15 → 18 | Declines linearly to zero | None |
|  |  | Automation change | Step | 14 → end | Label only | SOP v2 (change to automated dispensing) |
| Case study 3: passage drift | LNCaP, PC3 (16 × 1) | Culture viability loss (LNCaP) | Ramp | 14 → 29 | Viable fraction −45% at peak; extra seeding CV +0.25 | None |
|  |  | PC3: no events (event-free comparison) | — | — | — | — |

## Results

To test the application and workflow of CORAL as a user would, we analyzed each dataset without reference to the injected events, asking the three questions in order, using default parameters and only the information available in CORAL, and compared the answers to the ground-truth afterward:

**1. Can I trust this assay?** Is each plate/experiment high enough quality to use? Are technical artifacts, batch effects, or outlier wells compromising the results?
**2. Are the cells behaving as expected?** Are the cells healthy at the time of screening? Do they respond to reference compounds consistently across experiments and passages?
**3. What changed, and why?** Is quality or cell behavior shifting over the course of the campaign, and does the change line up with a recorded event such as a new reagent, instrument, or protocol?

### Use Case 1: Stable campaign with one broken experiment

We began with the PC3 campaign (24 experiments, two plates each). In 23 of 24 experiments assay quality was high and stable: experiment-averaged *Z*′ ranged from 0.86 to 0.92, average replicate *CV* from 2.5 to 3.5%, and *SSMD* from 15 to 40, with well-separated raw controls (Figure 3b). Clearly, experiment 900018 is an exception. Its 100% control signal fell and scattered on one plate (180-300k versus 350-390k on the other), several kill-control wells rose to 50-60k, *Z*′ fell to 0.56 (below the −3 SD band but still above a 0.5 cutoff), average *CV* rose to 12.3%, and *SSMD* fell to 3.7. The plate map localized the problem to plate 1037 (*Z*′ 0.24; average *CV* 21.7%; both red), with a kill-control replicate *CV* = 119% and 10 of 24 treatment replicate groups flagged red, distributed across the plate and not clustered at an edge or dose range (Figure 3a). The failure was evident only at the plate level and against the campaign’s own history: the plate’s *SSMD* (3.74) remained above the beige threshold of 3, and the *Z*′ and *CV* were flagged beige, not red. We can therefore trust every experiment except plate 1037 of experiment 900018, after confirming that companion plate 1036 of exp 900018 passes filters.

**Figure 3:**
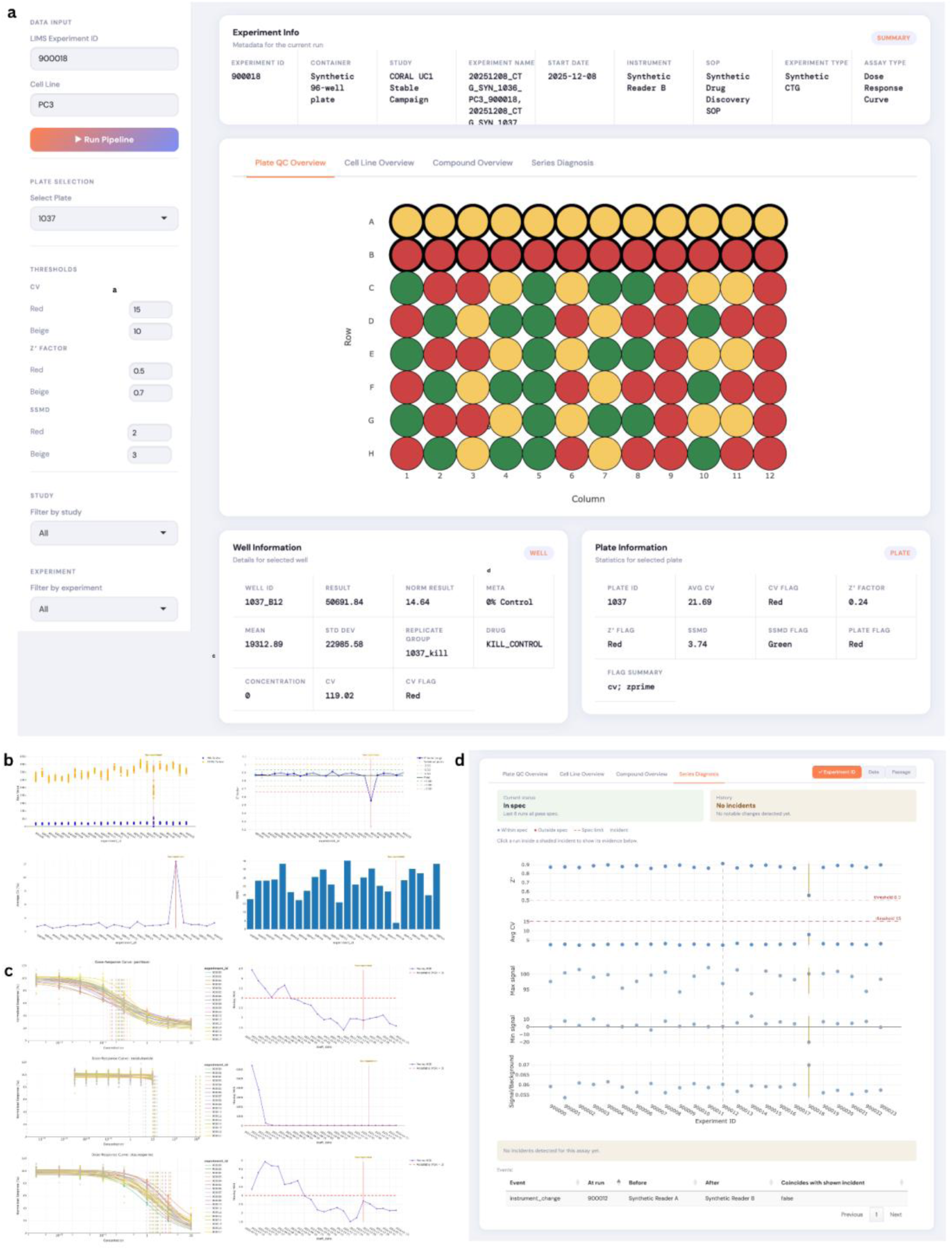
Use Case 1: stable PC3 campaign with one failed plate. (a) Plate QC Overview for plate 1037 of experiment 900018, with well and plate information tables (Z’ 0.24, average CV 21.7%, kill-control replicate CV 119%). (b) Cell Line Overview across the 24 experiments: raw 0% and 100% control values (top left), experiment-averaged Z’ with SD bands (top right), average CV (bottom left), and SSMD (bottom right); experiment 900018 is marked. (c) Compound Overview for paclitaxel, enzalutamide, and staurosporine: dose-response curves overlaid across experiments (left) and moving MSR with the acceptance threshold of 3 (right). (d) Series Diagnosis view showing no incidents or events corresponding to run 900018; only one event is reported, in which an instrument change occurs at run 900012, but since this doesn’t coincide with an incident, it is not flagged.

To judge cell health, we asked whether each reference compound produced a consistent response across the campaign, using overlaid dose-response curves and the moving *MSR* (Figure 3c). Staurosporine and paclitaxel gave tightly overlapping curves across all 24 experiments, with the expected pharmacology: staurosporine produced steep, complete curves reaching ∼10% viability at 10 µM, and paclitaxel produced a potent, partial response plateauing at ∼20-30% viability. Fitted IC_50_s were stable on a log scale, spanning roughly half a log unit for each compound (staurosporine 1 - 3.5 µM; paclitaxel 0.12 - 0.4 µM), with curves from early and late experiments interweaved and no sustained shift in potency. The moving *MSR* supported this: after exceeding the acceptance threshold of 3 over the earliest experiments (up to 4.9 for staurosporine and 4.5 for paclitaxel), it remained below 3 for the rest of the campaign, and at experiment 900018 the staurosporine *MSR* rose only from 1.75 to 2.7 and the paclitaxel *MSR* did not change, so the plate failure identified by Question 1 did not visibly affect reference potency. Enzalutamide gave flat curves at 90-100% viability across the tested range, with fitted IC_50_ extrapolated from ∼1 to >1,000 µM, the expected response of a non-responder (consistent with an AR-null line). Because extrapolated IC_50_s are essentially arbitrary, the enzalutamide *MSR* (up to ∼6 × 10¹¹) is not informative, and this compound was judged on curve shape and the persistence of the flat response. We concluded that the cells were behaving consistently based on stable, reproducible reference responses and the absence of IC_50_ drift.

To understand what changed over the campaign and why, we turned to CORAL’s Series Diagnosis view, which screens every QC metric longitudinally and surfaces any run or stretch of runs whose behavior cannot be explained as ordinary run-to-run noise to inform potential relevant QA criteria (Figure 3d). Applied to this study, there are no incidents flagged, since the problematic experiment 900018’s metrics don’t cross their respective threshold lines. Only a single event, centered on experiment 900012 and recorded as a change in plate readers, is reported. Critically, this event is separated from the drop in Z’ at experiment 900018: it neither starts near or extends into the run where the plate failure occurred, and no metadata event is recorded at or around 900018 that could explain the drop in *Z*′ and rise in *CV* on plate 1037.

This absence is informative. If the Question 1 failure reflected an assay-level problem (i.e. a reagent lot turning over, passage-related decline, instruments drifting out of calibration), it should register as a sustained signal or align with an event. Experiment 900018 has no companion problematic experiments nearby in the longitudinal record and no corresponding metadata change. Combined with the plate map showing that failure was across the entire plate rather than clustered at an edge or in a specific dose range, the most consistent explanation is a one-off, plate-specific event like contamination or a handling error isolated to that plate, rather than any cell line or assay-level degradation. Taken together, the three questions point to a single, consistent conclusion: the PC3 campaign as a whole can be trusted. CORAL’s workflow indicates only one concrete action: excluding plate 1037 of experiment 900018, whose results should not be used, while every other experiment, including companion plate 1036 of 900018, remains valid, with no evidence anywhere else in the campaign of drift, degradation, or a systemic quality assurance issue.

### Use Case 2: Chronic precision drift with recovery after instrument upgrade

Across this full campaign, the core QC metrics tell a consistent story: the assay itself is sound. Controls stayed well separated and tracked tightly together from the first experiment to the last, and the *Z*′-factor holds in a healthy 0.8-0.95 range throughout. *SSMD* shows the same pattern, remaining stable and strong across every experiment. The metric that stands out is the average CV: a clear, elevated peak sits in the middle of the campaign, apart from the otherwise flat, well-behaved values (Figure 4a,b).

**Figure 4:**
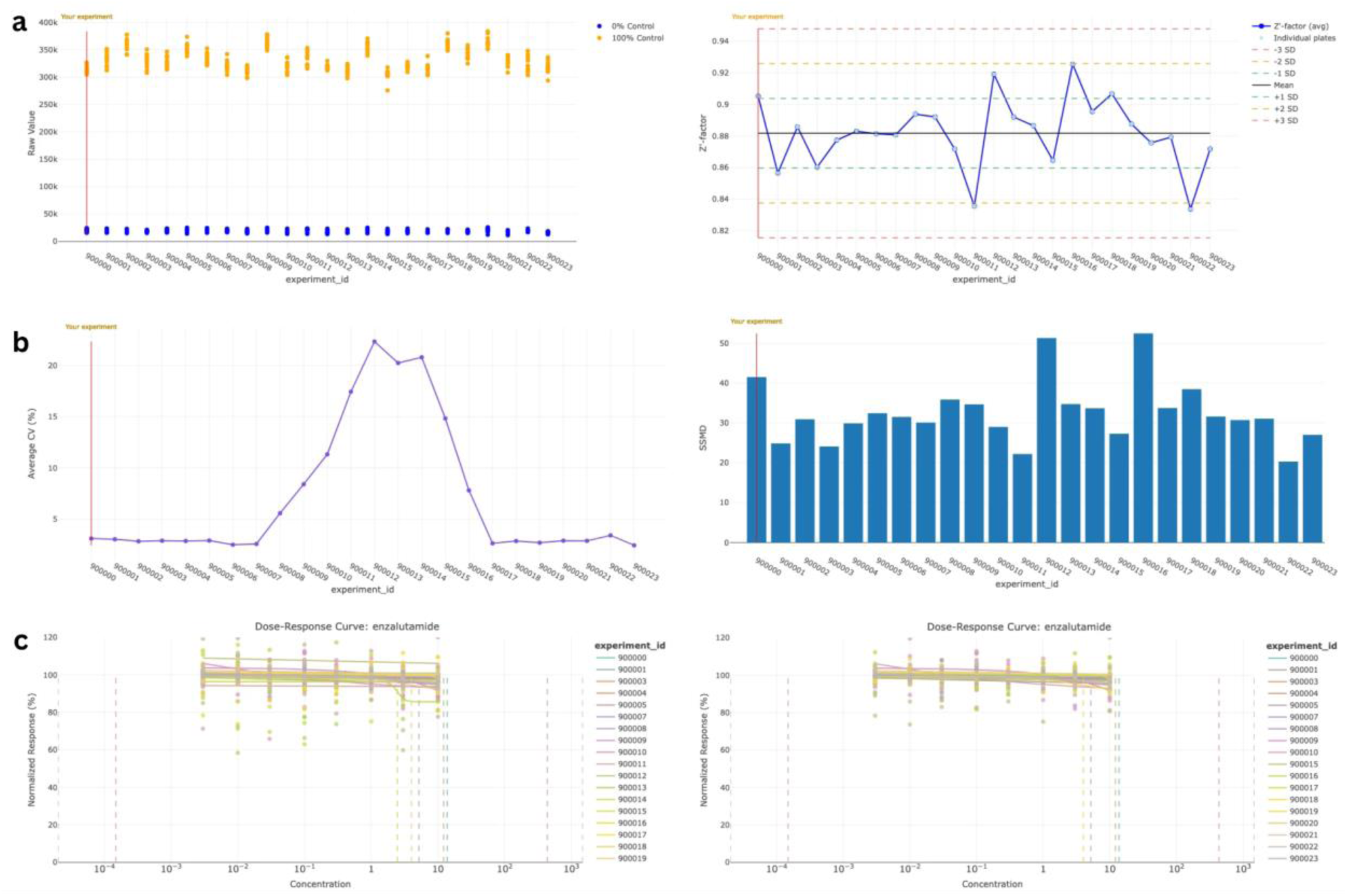
Use Case 2: chronic precision drift with recovery. (a) Raw 0% and 100% control values (left) and experiment-averaged Z’-factor with SD bands (right) across experiments 900000-900023, showing a stable assay window. (b) Average CV plotted against culture passage (left) and SSMD by experiment (right); average CV rises transiently and returns to baseline while passage continues to increase. (c) Enzalutamide dose-response curves before (left) and after (right) enabling “Remove flagged experiments”; the deviating curves localize to experiments 900011-900014.

The localized *CV* spike prompts a first hypothesis of cell line drift, since declining cell health or rising passage number tends to gradually hurt assay precision. To test this, we look at *CV* against culture passage directly. If the spike reflected genuine biological drift, *CV* should stay elevated as passage increases, since degraded cells don’t recover on their own. Instead, *CV* returns cleanly to baseline on the other side of the peak, holding at low, stable variance even as passage number continues to climb. Reinforcing this, the *CV* increase doesn’t show up in the plate controls: control-well *CV* stays tight through the same window where the average spikes. Since *Z*′ and *SSMD* are control-only metrics, their stability means the assay’s reference points, and by extension the cells generating them, were never compromised. Whatever drove the *CV* peak was isolated to specific treatment wells, not the assay or the cell line as a whole.

Dose response curves support the claim that the cells are behaving correctly. Enzalutamide curves are consistent for the entire campaign, holding the same shape and potency run to run, except for a handful of experiments that clearly deviate. After applying the “Remove flagged experiments” switch, the deviations localize precisely to experiments 900011–900014: the same window as the *CV* peak (Figure 4c). The two independent views agree that the event was confined to a short, specific run of experiments, not a gradual decline. Therefore, we conclude that the cells are generally healthy but have assay-level QC defects to resolve.

The Series Diagnosis view answers the ‘what changed and why?’ question. It flags the same run window as an incident, and the metadata event log records a standard operating procedure (SOP) change at experiment 900014 that introduced automated liquid handling, replacing a manual pipetting step, at the end of the incident window. Because the incident ends, rather than begins, at this event and CV then returns to baseline, the pattern is most consistent with a precision problem in manual dispensing that the switch to automation resolved, rather than anything wrong with the reagents or cells (Figure 5). Read together, the three views tell a single story: a transient loss of treatment-well precision that resolved with the automation changeover, not a sign of assay or cell line degradation. Because the injected drift began at experiment 8 of 24 (Table 1), CORAL detected it about four runs after onset, while its severity was still ramping up.

**Figure 5:**
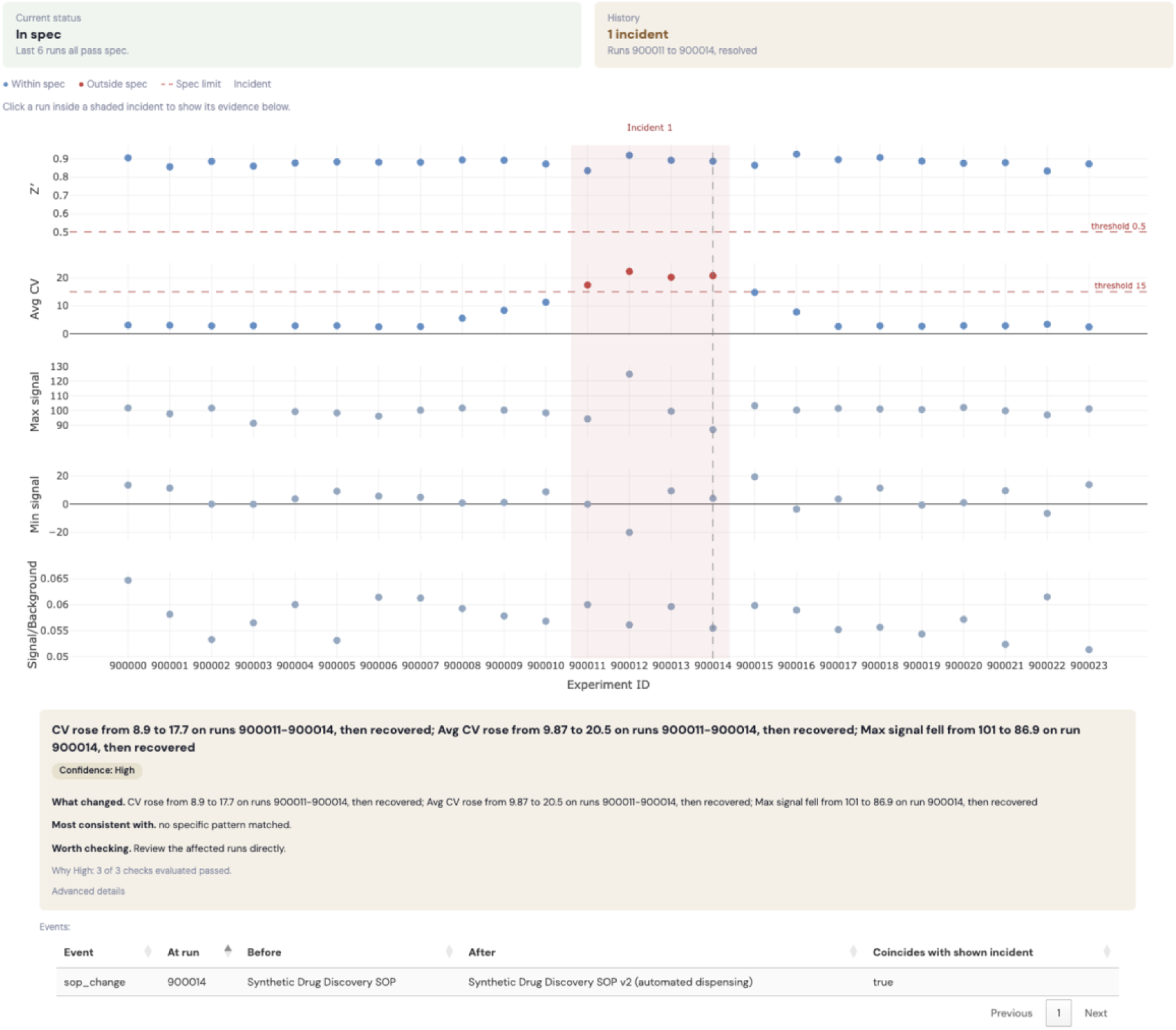
Series Diagnosis for Use Case 2. CORAL reports the assay as currently in spec and a single resolved incident spanning runs 900011-900014, drawn as one shaded band across all metric panels (Z’, average CV, maximum signal, minimum signal, signal/background). The narrative panel reports the rise in CV with high confidence (3 of 3 checks passed), and the event log shows that the SOP change introducing automated dispensing at run 900014 coincides with the end of the incident.

### Use Case 3: Cell line drift over passage and time

This campaign ran two cell lines: LNCaP and PC3, side by side under identical conditions: same reader, SOP, compound lots, and plate layout, with 16 experiments each, spanning passage 14 through 29. Running lines through identical campaigns gives each line’s history a built-in internal control: any change common to the instrument, SOP, or compounds should show up in all three; anything isolated to one line implicates that line specifically.

To test whether the assay could be trusted, we first compared QC metrics across both lines rather than looking at any one in isolation. PC3 stayed flat and well-behaved for the full 16 experiments. Average *CV* held in the 2.5-4% range and *Z*′-factor in 0.85-0.93 throughout, with no trend against either experiment order or passage. LNCaP told a different story: its raw 100% control signal declined steadily across the campaign even as the 0% control stayed flat near baseline, and plotting *Z*′-factor against culture passage directly shows a clear, progressive decline, from roughly 0.90 at passage 14 down toward 0.33 by passage 29, with individual plates dipping below zero near the end (Figure 6a, b). Because this pattern appears in only LNCaP, the assay itself (i.e. reader, protocol, plate layout) is most likely not the cause.

**Figure 6:**
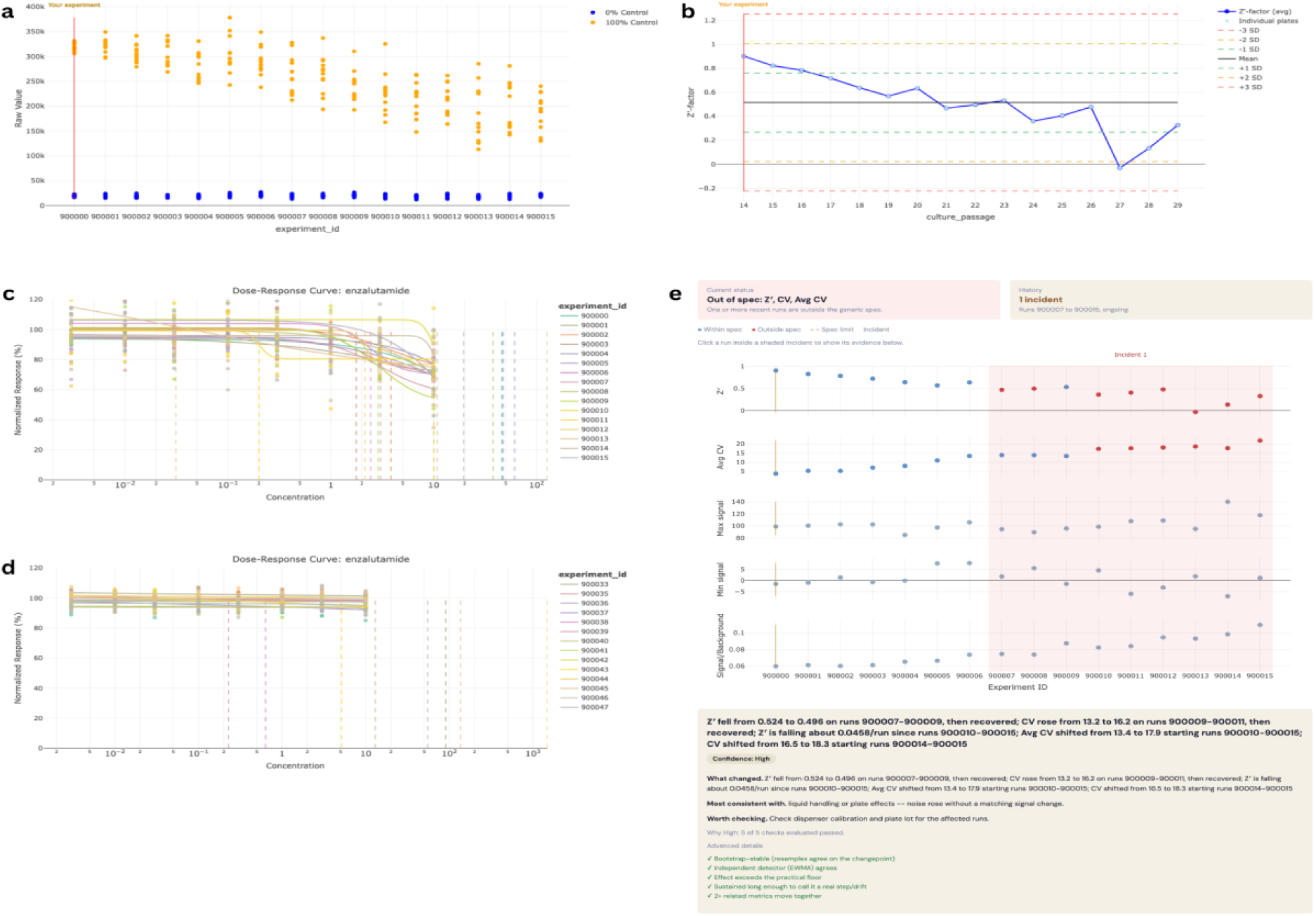
Use Case 3: passage-dependent decline of LNCaP. (a) Raw 0% and 100% control values across experiments, showing progressive loss of 100% control signal. (b) Experiment-averaged Z’-factor versus culture passage (14-29), declining from roughly 0.9 to 0.3. (c) LNCaP enzalutamide dose-response curves colored by run date, with later runs diverging from earlier runs. (d) PC3 enzalutamide curves over the same period remain flat and overlapping. (e) LNCaP Series Diagnosis view: out of spec on Z’ and CV, with one ongoing incident spanning runs 900007-900015.

Therefore, we must check whether the cells themselves were behaving as expected. Looking at the reference dose-response curves for PC3, curves stayed tightly overlapping and consistent across the full campaign (Figure 6d). By contrast, the LNCaP curves increasingly diverge from one another as the campaign progresses. Later-dated runs separate from earlier, tightly-clustered curves, consistent with a culture whose assay window and response consistency are eroding over time rather than a single bad run (Figure 6c). This matches what we expect from cell-level drift: declining cell viability with rising variability. Fewer live cells per well, more plate-to-plate scatter in how many of them are seeded, and a progressively noisier readout. We can also conclude, by comparing PC3 and LNCaP over the same time frame, that the change in readouts is not due to degradation of the enzalutamide compound stock.

Finally, to ask what changed and why, we turned to LNCaP’s Series Diagnosis view (Figure 6e). It reports LNCaP as ‘currently out of spec’ on *Z*′-factor and average *CV*, with an incident spanning experiments 900007-900015 that is marked ongoing, meaning that, unlike Use Case 2’s transient dip, the metric has not returned toward baseline by the end of the campaign. This distinction matters: an ongoing, unresolved decline is the signature of a continuing process (cell health eroding with passage) rather than a one-off technical event. Cross-referencing the incident against the recorded metadata rules out every shared, assay-level explanation: there is no instrument change, SOP change, and compound lot change anywhere in the campaign for either line. This leaves culture passage as the only variable that moves together with LNCaP’s decline and not with PC3’s stability.

Taken together, the three questions converge on a single explanation: the assay and compounds are sound and associated QC metrics are working as designed. PC3 remained stable on the same instrument, SOP, and reagents throughout and thus, the signal is specific to LNCaP’s own culture health declining as passage number climbs. Because the incident is reported as ongoing rather than resolved, the practical recommendation is to stop using this LNCaP stock going forward (e.g. around passage 20-21, where the incident first crosses into spec failure) rather than expecting the QA metric to recover on its own, and to thaw a fresh, lower-passage stock for future campaigns with this line.

## Discussion

CORAL is built on the premise that no single quality-control metric adequately captures assay stability, because each metric is sensitive to a different failure mode and blind to others. Rather than relying on a primary acceptance criterion, CORAL computes a panel of plate-level and experiment-level metrics whose individual weaknesses are deliberately offset by the strengths of the others, and then interprets them jointly to develop longitudinal QA protocols. This is particularly important in a small-laboratory, assay-development setting, where control-replicate counts are low, baseline signal intensities vary across passages, and multiple instruments and study types contribute to a single cell line’s history. Across the three campaigns a per-plate Z’>0.5 criterion alone would have flagged only the failed UC1 plate and, late in the campaign UC3 decline, and would have missed the UC2 drift completely.

Agreement between *Z*′ and *SSMD* indicates a stable window, while divergence signals that the control distribution should be inspected. Both, however, are normalized, dimensionless quantities that cannot distinguish a genuine loss of biological signal from a shift in normalization or report which control is responsible for a decline. Raw control values supply exactly the information the normalized metrics discard. In the UC3 passage-drift study, the 100% control signal fell in LNCaP but not in PC3 under identical conditions, pointing directly to a loss of culture viability rather than any shared reagent or instrument cause. The UC1 PC3 study shows the complementary case: *CV*, plate maps, and *SSMD* isolated a single catastrophic plate and the failure pattern was itself diagnostic of a plate-specific handling event rather than a systemic one. Across these two studies, *CV*, *Z*′, and raw controls each answered a different question, and no single one of them would have told the whole story alone.

The second layer of the panel addresses the reliability and reproducibility of pharmacology. A high-quality assay window ensures only that dose-response curves can be resolved, not that the resulting potencies are reproducible across runs and campaigns. Cancer cell models are genetically unstable, and this instability can appear as both abrupt and gradual shifts in drug response [15]. Morphological profiling and complex statistical models have been proposed to track this variability, but both require additional resources and analytical expertise that small and mid-sized laboratories often lack. Reference compounds offer a simpler alternative: the response of a well-characterized model to a compound with known biology shows whether the cells behave consistently across experiments, time, and passages. For most cancer cell models, the genotype and dependencies are known, so an appropriately chosen reference compound can confirm or refute that cells are behaving as expected. A useful panel pairs a compound with known activity and biology (i.e. enzalutamide and AR status [29, 30]) with one active in every line (paclitaxel) because only pan-active compounds can test integrity across many lines. Because no robust ground-truth IC_50_ exists for a given cell line in a given laboratory, we judge cell health not by agreement with a literature value but by whether IC_50_s and dose-response curves remain reproducible over a campaign. Such reproducibility indicates that the cells are behaving consistently, and thus pharmacological responses to novel compounds can be trusted. *MSR* captures that reproducibility directly. Because it scales exponentially with the variance of log potency, it is sensitive to degenerate fits: in UC1, enzalutamide’s extrapolated IC_50_s inflated its *MSR* to physically meaningless values, while staurosporine and paclitaxel gave an *MSR* that exceeded the acceptance threshold of 3 only in some early experiments before settling below it for the remainder of the campaign. Assay quality and potency reproducibility must be assessed separately, and *MSR* becomes trustworthy only once degenerate fits are removed, which is an operation CORAL performs transparently via its flagged-experiment filter.

Beyond cell health, the same dose-response views can be read as a check on the compounds themselves. Characteristic changes in curve shape point toward different explanations. Rightward shifts may indicate reduced compound potency or altered cellular sensitivity; elevated lower asymptotes may reflect incomplete inhibition, insufficient exposure, or compound degradation; and increased replicate dispersion at higher concentrations may suggest solubility limitations, precipitation, or dosing inconsistencies. By evaluating the assay, cells, and compound within the same longitudinal record, CORAL can help separate these possibilities. For example, if assay quality metrics and reference compound responses remain stable while a particular compound’s curves shift, flatten, or scatter, the compound itself becomes the leading suspect, indicating a degraded stock, a faulty dilution series, or a compound that has precipitated. This “bad compound, good cell line” case could otherwise be misread as a loss of biological activity. Conversely, when several compounds shift together in one cell line but not in another, the cell line is implicated rather than the compound. UC3 applied this logic in the exclusion direction: because PC3 curves for the same enzalutamide stock were stable over the same period, compound degradation could be ruled out as the cause of LNCaP’s decline. In this way, the dose-response layer serves as a compound quality check in addition to a cell line check.

Current approaches to investigate and diagnose variations in QC metrics and dose-response data include manually curating metadata across different systems, back-tracking technical and procedural changes, and making educated guesses for causality. CORAL instead aims to automate and reduce human bias from this process by incorporating longitudinal statistical-process-control methods over the metric panel. For each metric, CORAL first scans for short, self-reverting excursions (defined as one-to-three-run blips whose surrounding levels agree before and after) independently of any sustained trend, so a brief contamination event is never confused with, or masked by, a slower drift. The remaining series is then investigated for a sustained change, a step located by changepoint detection, and a slow ramp or drift. An accepted change must be stable under resampling, cross-checked with an exponentially weighted moving average control chart, and must cross the metric’s user-adjustable ‘Red’ threshold line. A real but still-safe QA trend is recorded but not raised as something to act on, whether it involves QC metric or assay workflow changes.

Across the studies, this produced genuinely distinct, interpretable signatures. In UC2, a sharp, short-lived rise in CV coincided with a SOP change introducing automated liquid handling and resolved within a handful of runs, which CORAL reported as a resolved incident. In UC3, LNCaP’s passage-driven decline shows the opposite signature: a sustained drift with no recovery by the latest experiment of the campaign, reported as ongoing. That resolved vs. ongoing distinction is diagnostically useful: one damaged plate requires a different response than a chronic, unresolved decline. CORAL concludes this programmatically and reports it, rather than leaving the analysis to the user. The value comes from pairing this with experimental metadata. Combining metrics with tracked data about pipetting instruments, SOPs, passages, and lot changes lets a genuine procedural shift (UC2) be distinguished from a biological one (UC3) and from an isolated, non-recurring event (UC1). The instrument change in UC1 illustrates how CORAL’s diagnosis layer uses QC metadata. The change from Reader A to Reader B raised raw 100% control signal in both cell lines, but since the assay-quality metrics were unchanged and no changepoint or flag was raised, this did not get flagged as a problematic incident. Metadata is used to attribute changepoints detected in the quality metrics, and an event that does not alter those metrics is not reported. This ensures that only changes that affect assay performance over time are alerted, avoiding alarms for every logged change.

## Conclusion

Reliable cell-based screening depends on knowing, on an ongoing basis, whether the assay, the cells, and the compounds can be trusted. CORAL reframes QC from a per-experiment filter into a longitudinal, system-level property by pairing plate-level quality metrics with reference compound pharmacology and an automated diagnosis layer, all organized by cell line identity and passage history. Interpreting these measures jointly allows the limitations of any one metric to be offset by the others. In three simulated campaigns with known ground truth, this workflow isolated a single failed plate without condemning its campaign, attributed a transient loss of precision to an automation change, and identified a progressive, passage-dependent decline in one cell line while excluding shared reagent and instrument causes, in each case using only the information available to the analyst. These results test detection and attribution on synthetic data, so validation on real screening campaigns, including dedicated testing of compound-level diagnosis, is the next step.

CORAL’s diagnostic QA value grows as experimental history and metadata accumulate. Because attribution is only as rich as the recorded context, capturing reagent lots, compound lots, operator identity, instrument calibration events, and liquid-handling platforms would widen the range of anomalies it can explain. With labeled outcomes, the same architecture could support decision recommendations and predictive alerts that anticipate assay degradation, while leaving acceptance decisions to the scientist. Such alerts could help laboratories plan cell line replacement, identify instruments with more variable performance, and isolate degrading compounds before further time and resources are spent.

These capabilities matter beyond any single campaign because screening data has increasingly been used to train artificial intelligence models of drug response, mechanism of action, and compound prioritization. Such models may learn an unflagged reader offset, degrading cell stock, or precipitating compound as if it were biology. Trustworthy training data therefore require QC at three levels: whether each plate and experiment is usable, whether cell line responses are stable across passage and time, and whether each compound behaves as expected. Within a longitudinal record, flagged runs could be excluded or down-weighted before training, and passage and incident histories could be used to stratify or audit datasets. Making this form of QC/QA accessible to small and mid-sized laboratories can help ensure that both models and campaign decisions reflect biology rather than drift.

## Author Contributions

M.U., F.U.S., J.S.H.L and X.C. conceived CORAL. M.U., F.U.S. and X.C. designed the software and study. F.U.S. provided the initial prototype dataset, from an earlier study, that informed the CORAL concept. M.U. developed the CORAL software. S.C. and A.C. contributed to data preprocessing, particularly the transfer of data from the internal laboratory information management system (LIMS) to the organization’s OCI storage, from which CORAL reads. R.B. developed the integration of wet-lab data with the LIMS and contributed expertise on the collected metadata and data structure. M.H. generated the wet-lab assay data and provided feedback on the usability and interactivity of CORAL throughout development. X.C. and F.U.S. reviewed and edited the manuscript.

## Acknowledgements

We acknowledge the staff at the Ellison Medical Institute. Shannon Mumenthaler and Katherin Patsch for providing guidance on the creation of test data for CORAL. Issa Saleeba Esaid for guidance on quality control pipelines and QC requirements for a drug discovery campaign. Naim Matasci, Nolan Ung, Zachary Traul, Riley Peterson for aid with the statistical design implementation of CORAL and Shiv Patre for assisting with setting up the Docker container and hosting server.

## Declaration of generative AI and AI-assisted technologies in the manuscript preparation process

During the preparation of this work, the authors used Claude Opus 5.3-5.5 for assistance with code cleanup to remove institute specific confidential information. The authors reviewed and edited the content as needed and take full responsibility for the content of the published manuscript.

## Data Availability

The codebase, including the R environment and simulated case study datasets, is publicly available in Zenodo at and Github at https://github.com/MuktaUbale/CORAL.

