## Supplementary Info for "Beyond per-plate QC: tracking assay stability and cell line health across longitudinal screening campaigns with CORAL"


---

### S1: Input Database Structure for CORAL Integration

All input data accessed through local files via `CORAL_DATA_PATH` must conform to a single fixed schema defined in `scripts/coral_schema.R`: `CORAL_EXPORT_COLUMNS`.

**Experiment / grouping keys:** experiment_id, start_date, culture_name, culture_passage
**Plate / well readouts:** container, result, meta (control wells must literally be "0% Control" / "100% Control"), norm_result, rg_concentration, rg_drug, drug_name**,** plate_id, well_id, replicate_group, mean, sd
**Pre-computed QC / fit columns:** cv, avg_cv, z_prime, ssmd**,** hill, min_value, max_value, rel50, abs50, rel50_lower_ci, rel50_upper_ci, abs50_lower_ci, abs50_upper_ci, rel50_extrapolate, rse, aic, bic
**Metadata:** study_name, experiment_name, instrument, sop, experiment_type, assay_type

`start_date` is coerced via `as.Date(as.POSIXct(...))` in `coral_postprocess_rows` and bad/blank values become `NA` rather than erroring. `result/rg_concentration/culture_passage` are coerced to numeric with suppressWarnings; non-numeric values become `NA` and only trigger a warning.

### S2: Cell Line and Compound Overview Metrics

Z′:

$$Z' = 1 - \frac{\left(3\sigma_p + 3\sigma_n\right)}{\left|\mu_p - \mu_n\right|}$$

Where $\mu$ and $\sigma$ are the mean and standard deviation of the positive ($p$) and negative ($n$) controls. Generally, $Z' > 0.5$ is interpreted as acceptable, values between 0 and 0.5 as marginal, and values below 0 as indicating overlapping controls and an unusable window.

CV:

$$CV = \frac{\sigma}{\mu} * 100\%$$

$CV$ is computed per positive and negative control group. The expected $CV$ indicating low variability is below 10%.

SSMD:

$$SSMD = \frac{\mu_p - \mu_n}{\sqrt{\left(\sigma_p^2 + \sigma_n^2\right)}}$$

Strictly Standardized Mean Difference ($SSMD$) quantifies control separation on a standardized scale, making it a more robust companion to $Z'$. Values are shown as absolute magnitudes; larger means stronger separation between positive and negative controls; common quality bands are $|SSMD| \geq 2$ (good) and higher for excellent assays. Consistent values run-to-run across metrics indicates a stable assay.

MSR:

For a trailing rolling window (default: 6 experiments), the $MSR$ was computed as

$$MSR = 10^{\left(2\sqrt{2} \cdot SD\right)},$$

where $SD$ is the standard deviation of the log10-transformed potency values within the window. This is the smallest fold-difference between two independently measured potencies that can be distinguished from assay noise. An $MSR < 3$ is displayed as the conventional acceptance criterion.[1]

4-PL:

Concentration-response data for each compound were fitted with a four-parameter logistic (4PL) model:

$$y = asym_{max} + \frac{asym_{min} - asym_{max}}{1 + (\frac{x}{IC50})^h},$$

where $y$ is the normalized response at compound concentration $x$, $max$ and $min$ refer to the upper and lower asymptotes, $IC50$ is the concentration producing a response halfway between them (the relative $IC50$), and $h$ is the Hill slope, with positive values describing a decreasing response. Responses were normalized to the on-plate controls, and fitting was performed by nonlinear least squares using the R package drc, with no constraints. Because extrapolated or poorly defined IC50 values can strongly inflate the MSR, flagged fits can be excluded from its calculation.

### S3: Thresholds, Parameters, Confidence Scoring Procedure

CORAL treats each QC metric as a longitudinal time series ordered by experiment run and applies statistical-process-control (SPC) methods adapted to the irregular sampling of real screening campaigns.[2–4] Each QC metric is treated as its own time series, modeled on a log scale for ratio-like metrics ($CV$, signal-to-background) and on its native scale for bounded ones ($Z'$, $SSMD$, raw signal). Additionally, since different cell lines occupy different baseline ranges and a line’s own baseline can shift legitimately over time, incidence detection and visualization is withheld until a metric has accumulated enough runs to judge from (the Maturity Gate) (Figure 1).

Rather than compare every assay to a single global threshold, each metric’s own run count sets how much the pipeline is willing to say about it: series under 10 runs are reported descriptively only with no control limits and no incidents raised,10-19 runs are provisional with changepoint and incident detection, and the full incident pipeline engage only once a metric reaches an established 20-run track record.  Different cell lines occupy different baseline ranges and since a given line’s baseline may legitimately shift, we want to withhold judgment until there is enough history to judge from.

To isolate a single anomalous run or short set of runs, CORAL first scans each series for short excursions: a candidate window is flagged only when its own level deviates from the surrounding runs by more than a conservative, series-specific threshold and the levels immediately before and after it agree with each other (i.e., the series returns to where it was). Because this scan tests every overlapping window with no global correction for the number of candidates examined, its deviation threshold is set substantially higher than the one used for the sustained-change tests described below, to keep the false-positive rate low.

Runs identified as excursions are set aside, and the remaining series is tested for a sustained change by comparing three candidate models: a constant level, a step (“events” located by the Pruned Exact Linear Time (PELT) algorithm,[5,6] implemented with the changepoint R package), and a monotone ramp (fit by Theil-Sen) selected using Bayesian Information Criterion (BIC), and a variance check for shifts in run-to-run spread. A step or ramp is reported only when it improves on the constant model by at least six BIC points, which is the conventional Kass-Raftery threshold for “strong evidence”.[7] A candidate change must then clear the Robustness Gate, which confirms it is both large enough to matter and not an artifact of a single noisy run. Otherwise the series is reported as showing no reliable change. An accepted step changepoint is further required to span at least four runs on each side to clear a practical-effect floor (at least one robust standard deviation of native-unit change, or a crossing of the metric’s generic spec bound), to be considered stable under a moving-block bootstrap, and to be corroborated by an independent exponentially weighted moving-average control chart flagging an out-of-control run in that same window. Each accepted region’s own boundary runs are then checked against its neighbors and reassigned where they sit closer to the neighboring level than their own, so that no reported region is shown as containing a run that had already reverted. A variance change is tested independently, by applying the same PELT/BIC search to the log of each run’s residual from a rolling local median (a change in variance manifests as a mean shift in that derived series), requiring at least a 1.5-fold change in variance and the same bootstrap-stability bar. We then quantify the changes in metrics in native units and test against the Incidence Gate, which separates a statistically real change from one worth flagging. Accepted incidents are merged across correlated metrics, scored for confidence, and summarized in the final report.

### S4: Generating Luminescence for Simulated Plate-Level Data

Each simulated plate is a 96-well layout and contains twelve vehicle controls, twelve positive controls, and three reference compounds tested at eight concentrations (0.003-10 µM, half-log spacing) in technical triplicates (72 treatment wells). True viability follows a four-parameter logistic (4PL) model. Potency, Hill slope, and the max/min asymptotes are redrawn for every experiment around cell-line- and compound-specific means, so that plate-to-plate spread within an experiment reflects measurement noise only and potency reproducibility is defined at the experiment level.

Luminescence for each well is generated as:

$$
\begin{aligned}
\text{expected} = {} & \text{background} + \text{background shift} + {} \\
& \text{plate gain} \times \text{experiment gain} \times \text{experiment signal} \times \text{seeding factor} \times {} \\
& (\text{kill signal} + (\text{live signal} - \text{kill signal}) \times \text{viability} / 100)
\end{aligned}
$$

$$
\text{result} = \text{signal scale} \times (\text{expected} \times \text{well noise} + N(0, \text{additive noise} + \text{extra noise}))
$$

Noise is composed at several levels and there is no true single-cell noise term. Experiment-level noise is drawn once and shared by all plates in the experiment; it includes a gain term and a signal-scale term, each with a 3% $CV$. Plate-level noise is a gain term with a 4% $CV$. Well-level noise includes seeding variability ($CV$ 0.03) and, under dispensing events only, multiplicative well noise. At the reader level, the simulator adds Gaussian noise. Dose delivery noise is the delivered concentration, calculated as the nominal concentration × lognormal variability ($CV$ 0.04) × an active-fraction multiplier × a dose bias.

Experiments occur on an irregular schedule, with gaps sampled from {4, 7, 7, 10, 14, 21} days. Passage number increments by one per experiment with no reset.

**Table S1: Simulated cell lines and reference compounds**

| Cell line | Compound | Response | log10(relative IC50) | Relative IC50 | Hill | Floor (%) | GDSC abs IC50 | Source |
|---|---|---|---|---|---|---|---|---|
| **PC3** | Staurosporine | Sensitive | +0.3 | 2.0 | 1.2 | 3 | 1.89 | GDSC, converted |
| | Paclitaxel | Partial | −0.6 | 0.25 | 1.0 | 25 | 0.55 | GDSC, converted |
| | Enzalutamide | Weak | +1.5 | 32 | 1.0 | 88 | not available | Non-responder (AR-null); published pattern |
| **LNCaP** | Staurosporine | Sensitive | −0.9 | 0.13 | 1.2 | 3 | 0.124 | GDSC, converted |
| | Paclitaxel | Partial | −2.1 | 0.008 | 1.0 | 30 | 0.0192 | GDSC, converted |
| | Enzalutamide | Partial | +0.9 | 7.9 | 1.0 | 50 | not available | Responder, low-µM range; published pattern |

Table 1 lists the parameters used for each cell line and compound. The relative $IC_{50}$ is the simulator parameter and is defined as the concentration at the midpoint of the fitted curve between its floor and the upper asymptote (100% viability). All compounds were tested from 0.003 to 10 µM with a 72 h exposure, matching the GDSC assay format. Each experiment includes run-to-run variation: relative $IC_{50}$ ($SD$ of log10 $IC_{50}$ of 0.10 for staurosporine, 0.12 for paclitaxel, and 0.18 - 0.20 for enzalutamide), the Hill slope ($SD$ 0.2), the floor ($SD$ 4), and the upper asymptote ($SD$ 4) around the values in Table 1. The GDSC absolute $IC_{50}$ for PC3 staurosporine (1.89 µM) is roughly 15-20-fold higher than the values for the other lines and was used as reported. Enzalutamide was not available in the GDSC data, so its values were set from the published response pattern by AR status, in which AR-null lines do not respond, lines expressing AR splice variants are more resistant, and AR-dependent lines respond in the low micromolar range.[8,9] Hill slopes and floors are assumed values that an $IC_{50}$ alone does not constrain.

Potency varies at two levels. Each cell line receives a campaign-level log10 potency offset drawn once from N(0, 0.08). The relative $IC_{50}$, Hill slope, and lower and upper asymptotes are then redrawn for every experiment from lognormal or normal distributions around cell-line- and compound-specific means ($SD$ of log10 $IC_{50}$ of 0.10-0.20, depending on the compound). Plates within an experiment share the same true curve, so plate-to-plate spread within an experiment reflects measurement noise only, and potency reproducibility is defined at the experiment level.

The staurosporine and paclitaxel $IC_{50}$ values were anchored to absolute $IC_{50}$ values reported for the corresponding lines in GDSC,[8–10] and DepMap[9,11] (LNCaP clone FGC, 72 h CellTiter-Glo). GDSC reports the absolute $IC_{50}$, where the fitted curve crosses 50% viability, whereas the simulator parameter is the relative $IC_{50}$. We therefore converted using:

$$abs\ IC_{50} = rel\ IC_{50} \times \left(\frac{max - min}{50 - min} - 1\right)^{\frac{1}{hill}}.$$

Floors were adjusted where needed so that the reported absolute $IC_{50}$ was attainable. Enzalutamide was not available in these datasets, so its values were set from the published response pattern described above.[8,9] Hill slopes and floors are assumed values that an $IC_{50}$ alone does not constrain. None of the parameters were fit to institutional plate data.

Each cell line was assigned three reference compounds with qualitatively distinct expected behavior: staurosporine as a potent, near-complete kill compound; paclitaxel as a potent, partial-effect compound; and enzalutamide as an androgen receptor (AR)-directed compound. Enzalutamide was modeled as weak in PC3 (AR-null, high floor, extrapolated $IC_{50}$) and partially effective in the AR-dependent LNCaP line, consistent with published screens in which enzalutamide response tracks AR status and AR-null lines generally do not respond.[8,9] Staurosporine and paclitaxel potencies were anchored to absolute $IC_{50}$ values reported for these lines in GDSC,[10,12] and DepMap[13,14]; enzalutamide is not characterized in either database, so its parameters were instead set from the published AR-status response pattern above. Full parameter values and the relative-to-absolute $IC_{50}$ conversions are given in Supplementary Methods, Table S1.

Luminescence for each well is generated from a hierarchical noise model combining experiment-, plate-, well-, and reader-level variability (full specification in Supplementary Methods, S3), so that no single term stands in for all sources of technical noise. Experiments occur on an irregular schedule typical of a real campaign, and passage number increments monotonically with no reset. Perturbations are injected as discrete events, each with a type, a shape, a severity, and selectors (cell line, compound, control class, plate, instrument, well) restricting which wells it touches. Four shapes were used: a step, which persists to the end of the campaign; a ramp, which rises linearly from zero to full severity across its listed experiments; a transient event, fully active only across its listed experiments; and a recovery, which declines linearly from full severity back to zero.

**Table S2: Preset Events used in Use Case Generator**

| Perturbation Event | Description |
| --- | --- |
| Dispensing problem | Extra well noise, delivered-concentration variability, and dose bias |
| Reader degradation | Background shift, added reader noise, gain change, and saturation |
| Culture viability loss | Reduced viable fraction and increased seeding heterogeneity |
| Compound degradation | Reduced active concentration |
| Singular plate failure | Signal scaling and added noise on a single plate |
| Metadata transition | Metadata field changes with no signal effect |

Perturbations are specified as events with a type, shape (step, ramp, transient, or recovery), severity, selectors (cell line, compound, control class, plate, instrument, well), type-specific parameters, and optional metadata changes. Six types of realistic events were used as inspiration for generating the case study datasets (Table 2). A ramp event rises linearly from zero at its start experiment to full severity at its end experiment and returns to baseline afterward; a recovery declines linearly from full severity to zero. Step events persist to the end of the campaign. Transient events are fully active from the first to the last listed experiment. Persistent effects are therefore modeled as steps.

The simulator writes two ground-truth tables: one row per configured event, and one row per well recording which events touched it, the true and nominal concentrations, and the uncorrupted normalized response. The exported CORAL data contain only instrument, SOP, culture passage, container, and assay and experiment type. Operator, reagent lot, liquid handler, compound lot, and culture batch are logged internally but withheld, so attribution is tested only on metadata CORAL can see.
